# CassavaLLM 1.0: a large language model for cassava biological research and genomic breeding

**DOI:** 10.64898/2026.12.02.770671

**Authors:** Weixiao Zhang, Xiangming Shang, Chaochao Li, Xiangnian Su, Zeyuan Liu, Meng Li, Yibo Bai, Jie Zhang, Linnan Wu, Qingqing Fu, Jianqiu Ye, Wei Hu, Yongfeng Zhou

**Author notes:** Corresponding authors: Y.Z.; W.H.; J.Y. These authors contributed equally to this study (Weixiao Zhang, Xiangming Shang).

## Abstract

Cassava (*Manihot esculenta Crantz*) serves as a critical tropical staple sustaining nearly one billion people, yet advances in cassava functional genomics and breeding are hindered by fragmented literature and heterogeneous multi-omics datasets. General large language models (LLMs) lack sufficient cassava-specific knowledge and are prone to hallucination, moreover, no dedicated LLM for cassava biology is currently available. Here we build CassavaLLM, the first domain-adapted LLM for cassava biological research and breeding, developed from the Qwen3.8-27B base model using continued pre-training followed by supervised fine-tuning on a curated corpus of cassava publications. Evaluations across gene function annotation, multi-omics interpretation and breeding-related questions show that the fine-tuned CassavaLLM model surpasses its base model on cassava-domain tasks with an 82% win rate. We further demonstrate that fine-tuning and retrieval-augmented generation act synergistically: fine-tuning shapes domain reasoning, whereas retrieval from multiomics and literature-abstract resources resolves failures in recalling long-tail gene regulatory information. Coupling CassavaLLM with this retrieval pipeline yields the CassavaLLM 1.0, which is freely available at https://www.cassavallm.com, providing an open-access AI tool to accelerate cassava biological research and genetic breeding.

## 1. Introduction

Cassava (*Manihot esculenta Crantz*) is the sixth most important food crop worldwide and the third-largest source of dietary calories in the tropics, serving as a staple for nearly one billion people and underpinning the livelihoods and food security of smallholder farmers across sub-Saharan Africa, Asia and Latin America[1–3]. Biological research is inherently complex, the integration of existing literature and experimental data to support hypothesis generation; yet the rapid accumulation of biological data and the relentless expansion of the scientific literature present major challenges[4]. Over the past decade, the number of cassava-related publications has grown substantially, surpassing the capacity of traditional literature-mining approaches, and these constraints collectively impede progress in cassava functional genomics and breeding.

A promising solution to these challenges is the application of large language models (LLMs)[5]. The emergence of LLMs represents a paradigm shift in the processing of exabyte-scale, heterogeneous data, and AI agent systems have since extended the capabilities of LLMs from cognitive assistance to operational autonomy, creating transformative opportunities for addressing complex analytical tasks across diverse domains of biological research[6, 7]. Nevertheless, the development of LLMs for plant biology faces several obstacles. Training data derived from plant research remain limited, and agricultural applications have received far less attention than those in chemistry, medicine and molecular biology[8]. Consequently, the applicability of LLMs in agricultural research remains underexplored[9], and these models show limited effectiveness in specialist domains that demand high accuracy[10]. In addition, hallucination—erroneous or fabricated information arising from the misinterpretation of domain-specific terminology and the intrinsic characteristics of the models—remains a major concern[11]. Although crop-specific LLMs have been developed for potato and rice[6, 12], no comparable model currently exists for cassava.

To address these challenges and promote the accessibility of LLMs for advancing cassava research, we developed CassavaLLM by continued pre-training of the Qwen3.8-27B model[13] on 7,062 cassava-related documents (research articles and books/chapters) that encompass the most current and comprehensive advances in cassava research to date, followed by supervised fine-tuning on domain question–answer pairs. By grounding the model in curated domain knowledge, CassavaLLM mitigates the key limitations of general-purpose LLMs—namely static knowledge and the risk of hallucination—to deliver accurate, scientifically grounded responses. We further established a multifaceted evaluation framework to assess CassavaLLM across reference genome, gene function prediction, transcriptomic and metabolomic data, and variety breeding. Extensive benchmarking demonstrates that CassavaLLM outperforms its base general-purpose model on cassava-specific tasks, achieving an 82% win rate. To augment CassavaLLM with up-to-date gene- and omics-level knowledge, we coupled it with a retrieval-augmented generation (RAG) pipeline that integrates the latest genome annotation together with large-scale transcriptomic and metabolomic data, yielding the CassavaLLM 1.0 that can address complex questions in cassava biology through textual data. To facilitate broad accessibility and community adoption, the CassavaLLM 1.0 is freely available online at https://www.cassavallm.com without requiring an account, encouraging researchers to adopt the tool and thereby accelerating both the pace and depth of cassava biological research and breeding.

## 2. Materials and methods

### 2.1 Literature retrieval and screening

A literature search was conducted in the Web of Science Core Collection and NCBI PubMed using “cassava” or “*Manihot esculenta*” as keywords to query titles and abstracts. The search spanned 1 January 1940 to 31 July 2026 and returned 11,655 non-redundant records after cross-database duplicate removal. Titles, abstracts, journal information and DOIs were exported for subsequent screening.

To identify records genuinely centred on cassava research, the title and abstract of each record were submitted to the Qwen3.8-27B large language model, which was prompted to exclude records that merely mentioned cassava without treating it as the research subject. Screening was performed in two independent runs, and a record was retained if selected in either run (union of the two result sets). Records lacking abstract information were manually reviewed. This relevance screening yielded 7,553 records judged relevant to cassava research, covering cassava starch, production, metabolism, disease resistance and functional gene research.

Full-text PDFs were then sought for all 7,553 records. Of these , 7,062 PDFs were successfully obtained, whereas 491 records were excluded because full text was not accessible (e.g., no electronic full text, subscription restrictions, or non-English/non-article records). Each obtained PDF was converted to plain text/Markdown with MinerU (https://mineru.org.cn/)[14] while preserving the original document structure.

The converted texts were then cleaned and deduplicated. Cross-database duplicates had already been removed at the retrieval stage (11,655 non-redundant records). At the full-text stage, document-level duplicates were identified by exact matching of normalized DOI or, when DOI was missing, exact matching of normalized title; normalization included lowercasing, removal of punctuation and collapse of whitespace. No additional document-level duplicates were detected among the 7,062 PDFs, and cleaning removed non-body content (references, acknowledgements, supplementary captions and publisher boilerplate) without deleting any document. After cleaning and deduplication, 7,062 documents (research articles and books/chapters) were retained, collectively comprising approximately 8.5 × 10 tokens. This collection was designated as the curated cassava literature corpus used for continued pre-training.

### 2.2 Transcriptome, metabolome and genome data collection and processing

Publicly available cassava RNA-seq datasets were retrieved from the NCBI Sequence Read Archive (SRA). Raw sequencing reads were quality-controlled using fastp (v0.24.0)[15] and aligned to the AM560-2 reference genome[16] with HISAT2 (v2.1.0)[17]. Transcript abundance was quantified using StringTie (v2.2.3) and normalized to transcripts per million (TPM)[18]. For samples with biological replicates, the mean TPM across replicates was used as the final gene-level expression value to ensure robust quantification. Metabolomic and genomic data were obtained from the published CassavaDB database (https://nature.hainanu.edu.cn/CassavaDB/)[19].

### 2.3 Model development

CassavaLLM is a cassava-domain large language model developed by continued pre-training (CPT) and supervised fine-tuning (SFT) of Qwen3.8-27B, a 27.4-billion-parameter model from the Qwen3 series with a hybrid attention architecture that interleaves linear-attention and full-attention layers. Fine-tuning was performed with LLaMA-Factory using low-rank adaptation (LoRA; rank *r* = 32, scaling factor α = 64) applied to all linear layers, yielding approximately 1.17 × 10^^8^ trainable parameters (∼0.4% of the model).

### 2.4 Retrieval-augmented generation and context assembly

For retrieval-augmented generation (RAG), we built a retrieval library comprising 1,810 transcriptome datasets, 30 metabolome datasets and the AM560-2 reference genome annotations, together with 7,012 literature abstracts stored one per line in abstract.jsonl as JSON records with text and src fields. Each abstract was used as a single retrieval unit without chunking or overlap. Gene-level retrieval used exact matching of cassava gene identifiers (*Manes.XXGXXXXXX*) with keyword-based fallback, retaining at most MAX_KEYWORD_HITS = 5 gene-level entries. Abstract retrieval used exact/substring keyword matching. English query terms were extracted with a regular expression and Chinese terms mapped to English using a curated bilingual dictionary to support bilingual queries; each abstract was scored by the number of distinct query keywords it contained. We deliberately adopted this lightweight, fully interpretable scheme because (i) cassava gene identifiers and technical terms are matched exactly with high precision, (ii) it avoids the latency and maintenance of embedding models, and (iii) substring matching is robust to morphological variants. The top three abstracts were returned without reranking.

### 2.5 Training data, two-stage training and computational environment

For CPT, the curated cassava literature (research articles and books/chapters; ∼8.5 × 10 tokens) were retained for continued pre-training. The 11,655 records were therefore the raw retrieval set and were not used directly as CPT input; the 491 records without accessible full text were excluded before model training. For SFT, approximately 20,000 domain-specific question–answer pairs were synthesized from cassava literature with the assistance of a large language model.

A two-stage CPT → SFT strategy was used. During CPT, the base model was further pre-trained on the cassava literature for one epoch (648 steps). During SFT, the CPT-derived model was instruction-tuned over several iterations until the training loss converged to 0.66. Both stages used the same hyperparameters: the AdamW optimizer with a peak learning rate of 2 × 10^^−5^ under a cosine schedule with 3% warm-up; an effective batch size of 32 (2 per device × 8 gradient-accumulation steps × 2 devices); a sequence length of 4,096; bf16 mixed precision; FlashAttention-2; gradient checkpointing; and FSDP full-shard parallelism. Training was performed on the Sugon SCNet supercomputing platform using two Hygon DCU accelerators per job (64 GB of memory per device; DTK 26.04 toolchain). The software environment comprised Python 3.12, PyTorch 2.5.1 (Hygon das build), Transformers 5.8.0 and LLaMA-Factory 0.9.6.

### 2.6 Evaluation

The base, CPT and CassavaLLM models were assessed using three complementary approaches. First, perplexity (PPL) was computed on a cassava-domain validation set and a general-domain text set to quantify language-modeling ability. Second, for automated quality scoring, 50 cassava-domain questions were curated across five directions—gene function, starch quality, cyanogenic glycoside detoxification, transcriptome/metabolome, and breeding and stress resistance—and OpenAI o3 was used as an LLM judge to score each answer on accuracy (40 points), completeness (30 points), relevance (20 points) and clarity (10 points), for a total of 100 points. Third, retrieval-augmented generation was evaluated using the gene-level and abstract retrieval pipeline described in “Retrieval-augmented generation and context assembly”; the base model and the CassavaLLM 1.0 were probed with representative cassava questions to verify the complementary roles of domain fine-tuning and retrieval augmentation.

We did not enable web search, external retrieval, code execution, or tool use for any general-purpose LLM; where such features were available by default, they were explicitly disabled. General-purpose models were queried only with the user question and a fixed system prompt. CassavaLLM 1.0, in contrast, used its internal RAG pipeline.

## 3. Results

### 3.1 Overview of CassavaLLM development

We use CassavaLLM to denote the domain-adapted model obtained by continued pre-training (CPT) followed by supervised fine-tuning (SFT) of Qwen3.8-27B, and CassavaLLM 1.0 to denote the end-to-end question-answering system that couples CassavaLLM with a retrieval-augmented generation (RAG) pipeline. The public website serves the CassavaLLM 1.0.

The first step in developing CassavaLLM was to assemble a curated, domain-specific corpus of cassava research. To comprehensively capture cassava-related studies, we queried NCBI PubMed and the Web of Science Core Collection using "cassava" or "*Manihot esculenta*" as keywords in the title or abstract. The search, spanning from 1 January 1940 to 31 July 2026, retrieved 11,655 non-redundant records (research articles and books/chapters). To improve corpus quality, we used a large language model to analyse the titles and abstracts and to exclude studies that merely mention cassava without treating it as the research subject (Fig. 1A–C). This relevance screening yielded 7,553 records relevant to cassava starch, production, metabolism, disease resistance and functional gene research (Fig. 1D). Full-text acquisition yielded 7,062 PDFs; the remaining 491 records were excluded because full text was not accessible. After MinerU conversion, cleaning and deduplication, 7,062 documents were retained for continued pre-training (Fig. 1E).

**Fig. 1.**
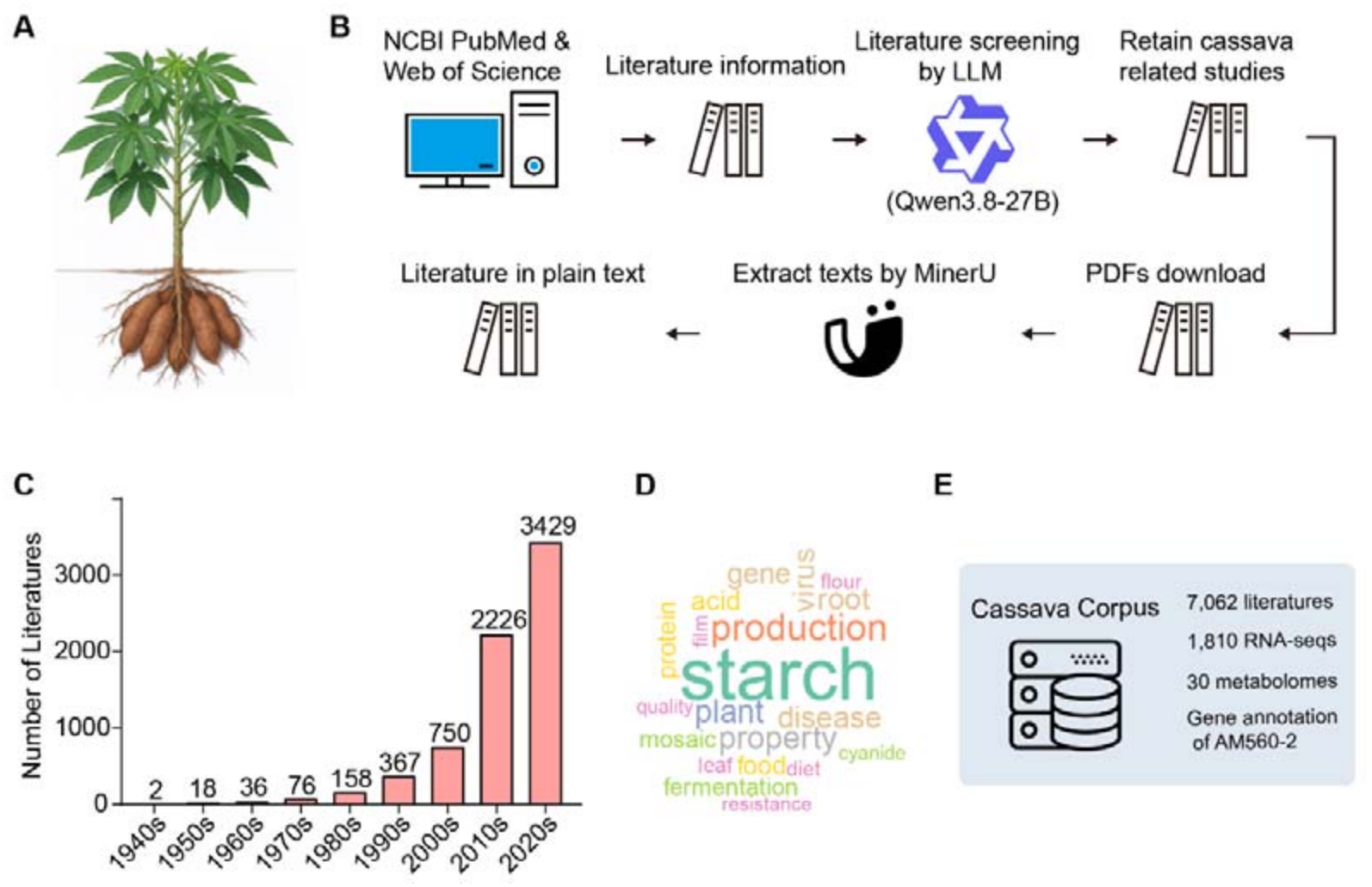
The Architecture and performance evaluation of the CassavaLLM. **A**, Schematic of cassava (Manihot esculenta). **B**, Pipeline of literature processing. **C**, Number of cassava publications per year, showing a marked increase in recent years; publications were retrieved from Web of Science and PubMed using "cassava" and "Manihot esculenta" as search terms in titles or abstracts (retrieval cutoff: 31 July 2026). **D**, Word cloud of research keywords in the cassava literature. **E**, Composition of the Cassava Corpus.

### 3.2 CassavaLLM construction

We built the cassava-domain model on the Qwen3.8-27B backbone, a 27.4-billion-parameter model from the Qwen3 series with a hybrid-attention architecture, using a two-stage strategy of continued pre-training (CPT) followed by supervised fine-tuning (SFT) (Fig. 2A). In the CPT stage, we continued pre-training the model for one epoch on the cleaned cassava-domain corpus, which consisted mainly of the full text of cassava research papers (approximately 8.5 × 10 tokens), for 648 steps. The training loss decreased from 1.32 to 1.23 (minimum ≈ 1.18), with no NaN values or divergence, indicating stable convergence (Fig. S1). In the SFT stage, we performed supervised fine-tuning on approximately 20,000 cassava-domain question–answer pairs synthesized from cassava research papers. After several rounds of iterative fine-tuning, the final training loss converged to 0.66 (Fig. 2B).

**Fig. 2.**
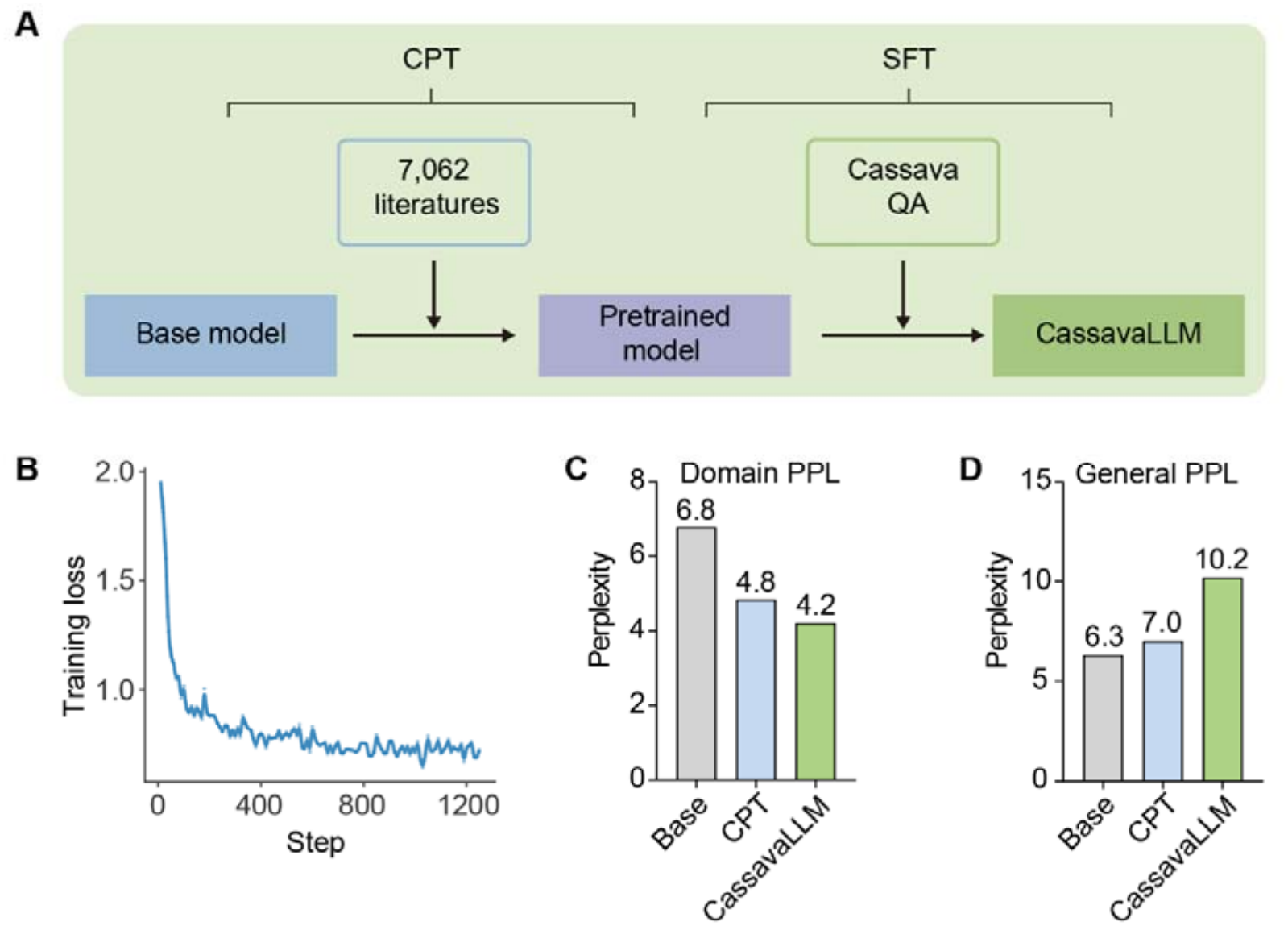
Training pipeline and performance of CassavaLLM. **A**, Training pipeline of CassavaLLM: the CassavaCorpus was used to further pre-train the Qwen3.8-27B base model, which was then fine-tuned on the CassavaQA dataset to yield CassavaLLM, a model tailored to cassava-specific questions. continued pre-training (CPT), supervised fine-tuning (SFT). **B**, SFT training loss curve. **C**, **D**, Perplexity (PPL) of the base, CPT and CassavaLLM on cassava-domain (**C**) and general-domain (**D**) text.

### 3.3 CassavaLLM evaluation

To quantify the models’ ability to capture cassava-domain knowledge, we computed the perplexity (PPL) of the three models (base, CPT and CassavaLLM) on a cassava-domain validation set and on a general text set. CPT reduced the domain PPL from 6.8 to 4.8 (a 29.41% decrease), and CassavaLLM further reduced it from 4.8 to 4.2 (a 12.5% decrease), whereas the general-domain PPL increased from 6.3 (base) to 7.0 (CPT) and 10.2 (CassavaLLM), indicating that domain-specific continued pre-training and fine-tuning substantially enhanced the model’s probabilistic modeling of cassava text while incurring a measurable cost to general-domain language modeling (Fig. 2C, D).

To objectively and quantitatively evaluate the models’ domain-specific question-answering capability, we compiled 50 cassava-related questions with validated answers provided by professors, postdoctoral researchers and graduate students. Using OpenAI o3 as an LLM judge, we scored the responses of the three models (base, CPT and CassavaLLM) to these 50 questions across four dimensions—accuracy (40 points), completeness (30 points), relevance (20 points) and clarity (10 points)—for a maximum total of 100 points. The 50 questions covered five topics: gene function, starch quality, cyanogenic glycoside detoxification, breeding and stress resistance(Fig. 3A).

**Fig. 3.**
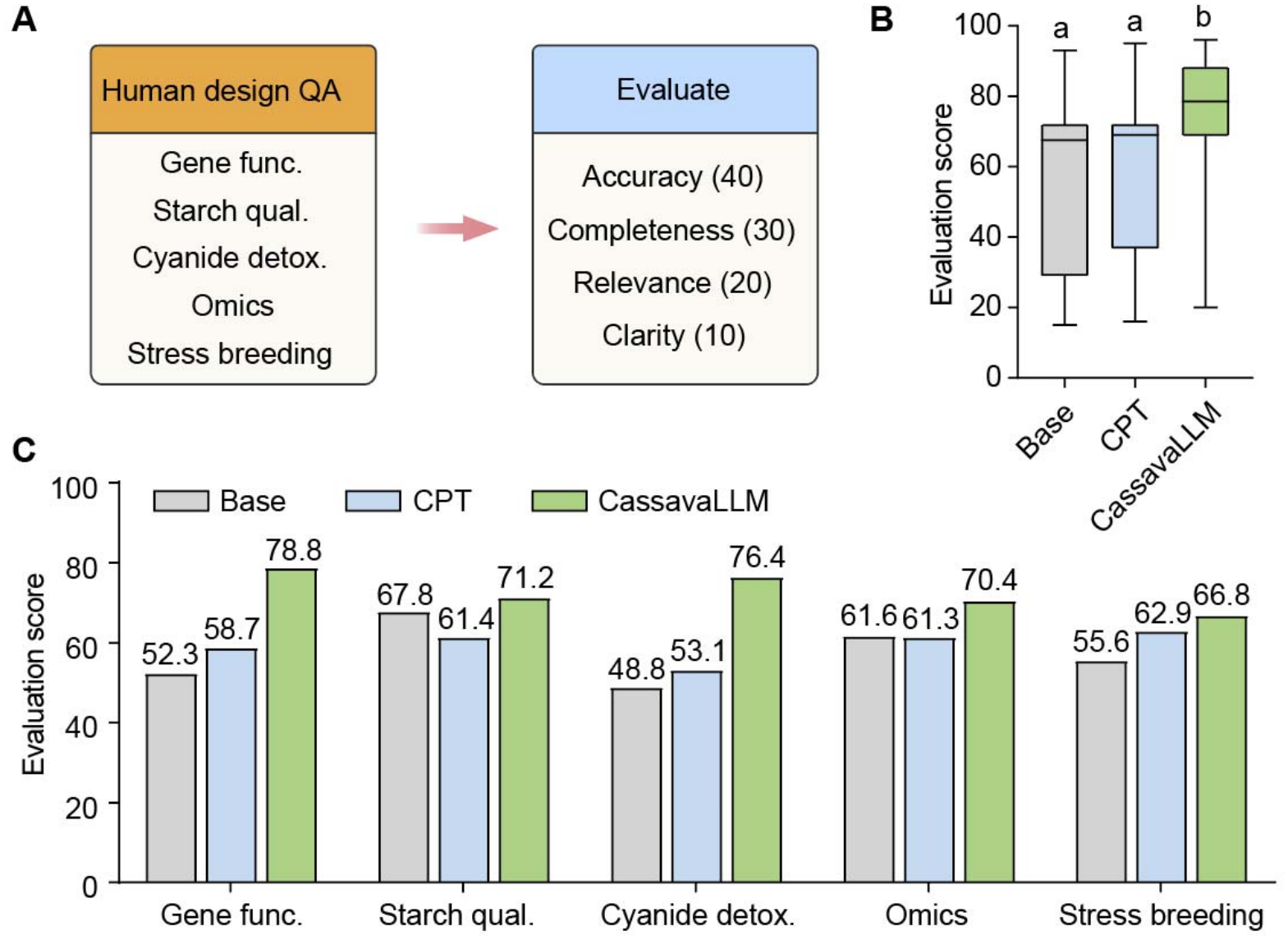
Evaluation of cassavaLLM on the human design QA dataset. **A**, Overview of the human-centric evaluation. **B**, Overall scores of the base, CPT and CassavaLLM models. **C**, Evaluation scores of the base, CPT and CassavaLLM across different Human Design QA categories.

Overall scores showed a monotonic increasing trend: base (57.0) < CPT (60.1) < CassavaLLM (75.1). In a pairwise evaluation of the same 50 questions, CassavaLLM outperformed the base model in 41 of 50 comparisons (9 losses, 0 ties), corresponding to an 82% win rate. Relative to the base model, CPT yielded a modest gain of 3.1 points, and CassavaLLM improved on CPT by 15 points, indicating that supervised fine-tuning was the principal source of gains in question answering, whereas the marginal contribution of CPT was relatively limited (possibly owing to its corpus size) (Fig. 3B). By dimension, CassavaLLM showed clear improvements over base in accuracy (+8.28) and relevance (+4.19) (Fig. S2). Field-wise evaluation further revealed marked improvements in gene function (52.3 → 78.8; +26.5 points) and in cyanogenic glycoside detoxification (48.8 → 76.4; +27.6 points), reflecting the enrichment of these topics in the cassava literature used for fine-tuning (Fig. 3C).

Notably, starch quality improved only modestly between base and CassavaLLM (67.8 → 71.2), whereas gene function (+26.5) and cyanogenic glycoside detoxification (+27.6) improved markedly (Fig. 3C). This indicates that the gains from fine-tuning were topic-dependent, reflecting the uneven coverage of topics in the SFT data.

### 3.4 Validating the complementarity between fine-tuning and retrieval augmentation

Recent studies have shown that integrating external knowledge graphs into large language models can enhance their reasoning and data-integration capabilities[20, 21]. Motivated by these findings, we coupled the fine-tuned CassavaLLM model with a retrieval-augmented generation (RAG) pipeline that integrates 1,810 transcriptome datasets, 30 metabolome datasets, gene annotations from the AM560-2 reference genome, and the 7,012 curated cassava publication abstracts, yielding the CassavaLLM 1.0 (Fig. 4A). To illustrate the value of retrieval, we considered a specific gene-function question: when asked about the function of the protein encoded by the cassava gene *Manes.08G022400*, the base model—lacking the relevant knowledge—generated repetitive, irrelevant continuations and ultimately failed to produce a usable answer, whereas the fine-tuned CassavaLLM model alone produced drifting or erroneous functional descriptions of the same gene across repeated evaluations. By contrast, the CassavaLLM 1.0 retrieved the corresponding gene-level entry in a single step and precisely identified the encoded protein as 1,4-α-glucan branching enzyme (Fig.S3), underscoring how retrieval complements fine-tuning.

**Fig. 4.**
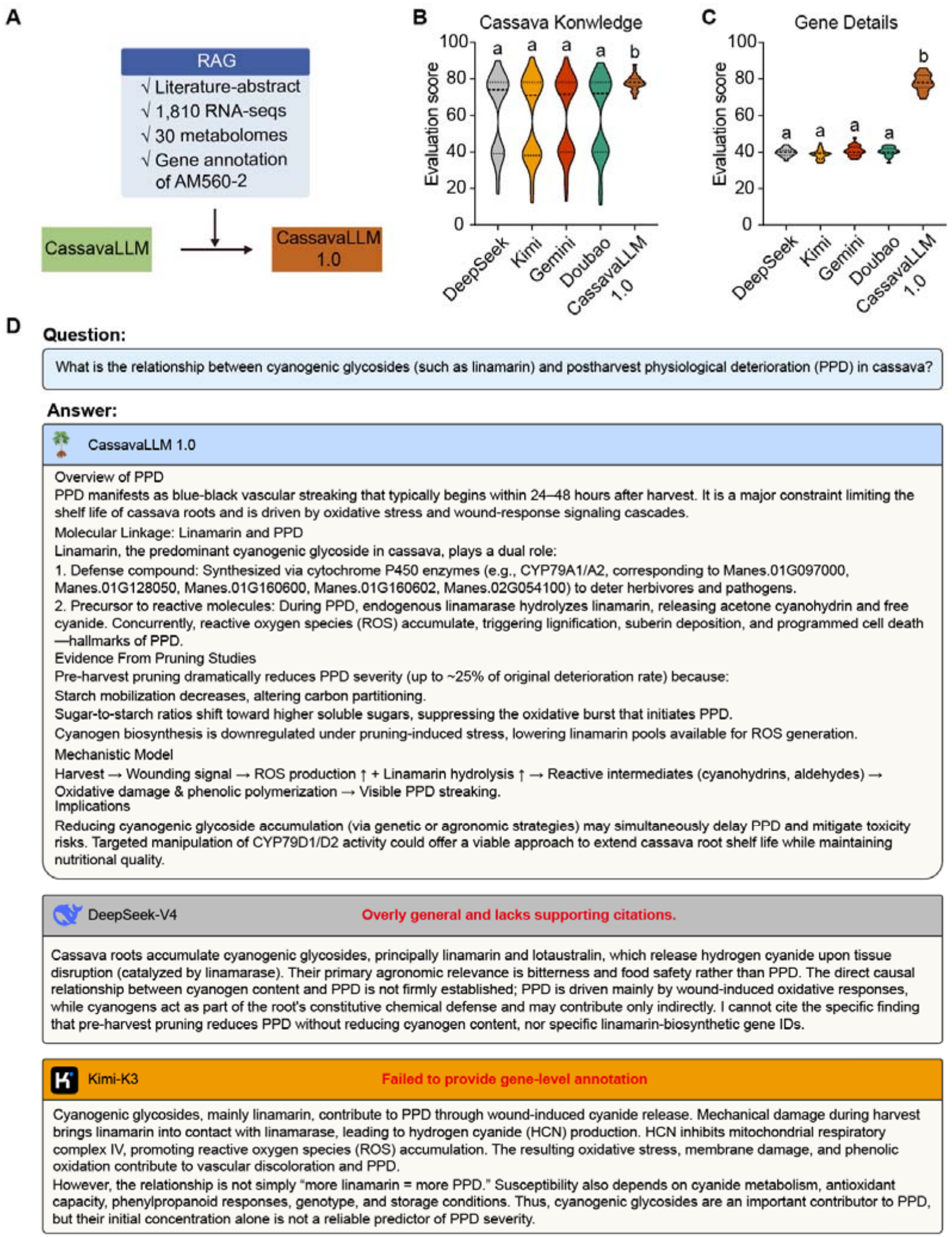
RAG workflow and performance evaluation of the CassavaLLM 1.0. **A**, **RAG workflow of the CassavaLLM 1.0. B-C**, Performance comparison between the CassavaLLM 1.0 and general LLMs in (**B**) cassava knowledge queries, (**C**) gene detail comprehension. **D,** Models were tasked with answering the query: “What is the relationship between cyanogenic glycosides (such as linamarin) and postharvest physiological deterioration (PPD) in cassava?” Tested models included the CassavaLLM 1.0, DeepSeek and Kimi-K3; errors are highlighted in red.

To evaluate the system more comprehensively, we collected 20 additional gene-understanding questions designed to probe the gene database, complementing the 50-question benchmark. This is a system-level comparison: CassavaLLM 1.0 was evaluated with its internal RAG pipeline, whereas the general-purpose LLMs were queried without external retrieval. The results therefore reflect the performance of the complete CassavaLLM 1.0 system rather than an isolated comparison of model weights. We then compared CassavaLLM 1.0 with state-of-the-art general-purpose LLMs—DeepSeek V4, Kimi K3.1, Gemini 4, and Doubao Seed 2.1—using the same scoring rubric as in the previous evaluations. CassavaLLM 1.0 outperformed the general-purpose LLMs on cassava-specific tasks. In cassava knowledge tasks, it produced more stable responses, whereas the general-purpose LLMs showed polarized scores, likely owing to their incomplete training corpora (Fig. 4B). In gene-detail comprehension, it showed a clear advantage, supported by its dedicated cassava gene database (Fig. 4C). For example, when asked, “In cassava, on which chromosomes are amylopectin biosynthesis-related genes broadly distributed? Please list three chromosomal locations and their corresponding representative gene IDs,” CassavaLLM 1.0 returned a clear and complete answer (Fig. S4A,B).

For the question “What is the relationship between cyanogenic glycosides (such as linamarin) and postharvest physiological deterioration (PPD) in cassava?” (the cyanogenic glycoside–PPD relationship), CassavaLLM outperformed both DeepSeek and Kimi in gene-level specificity and mechanistic grounding. It identified specific linamarin synthase loci and their tissue-specific expression, correctly attributed linamarin biosynthesis to cassava’s own CYP79D1/D2 enzymes[22], and correctly attributed pruning-induced PPD delay to altered sugar-to-starch partitioning rather than cyanogen removal[23]. In contrast, DeepSeek provided only a general statement lacking gene-level detail, whereas Kimi supplied no gene-level annotation.

## 4. Discussion

Cassava biology has accumulated a large but fragmented literature and omics resource base, and general-purpose LLMs remain poorly suited to this specialist setting because they lack exposure to cassava-specific terminology, gene-level evidence and experimental context. We developed CassavaLLM as a domain-adapted model on Qwen3.8-27B, trained on 7,062 cassava publications and books; coupled with a retrieval pipeline integrating curated transcriptomic, metabolomic and genome-annotation resources, it constitutes the CassavaLLM 1.0. To our knowledge, CassavaLLM is the first LLM dedicated to cassava biology. Its performance on cassava-specific tasks, including an 82% win rate over the base model, indicates that domain adaptation can make LLM assistance practically useful for cassava research rather than merely fluent.

A key lesson from our evaluation is that domain adaptation and retrieval augmentation serve different functions. Fine-tuning equips the model with the language, reasoning patterns and dialogue conventions of cassava science, but it does not guarantee reliable recall of long-tail genes or precise omics facts. The RAG pipeline—which integrates a library of transcriptomic and metabolomic datasets, genome annotations and literature abstracts—addressed this gap in our controlled example, retrieving the correct gene-level entry and identifying the encoded protein in a single step. We therefore view fine-tuning and retrieval as complementary components of the CassavaLLM 1.0; future development should optimize their interface rather than rely on either alone.

Several limitations remain. CassavaLLM can still hallucinate, especially for specialized queries, and in our evaluation hallucinations were sometimes difficult to separate from retrieval failures because both produce incorrect answers. The lack of a comprehensive, structured cassava knowledge graph limits the model’s ability to validate and anchor its outputs. A more complete knowledge graph, integrated as a verification and retrieval layer, would likely reduce fabricated responses and improve reliability. In addition, the cassavaQA dataset (the ∼20,000 SFT QA pairs), although central to supervised fine-tuning, inherits gaps and biases from the literature, covering some topics and experimental conditions better than others. Broader topic coverage, more diverse question formulations and stricter answer validation would improve performance on complex or nuanced queries and would also help mitigate hallucination.

Future work should therefore prioritize knowledge representation and data quality alongside model capability. We plan to build a structured cassava knowledge graph and to incorporate emerging data types, including single-cell sequencing and spatial transcriptomics, by converting high-dimensional datasets into representations that the CassavaLLM 1.0 can query and reason over. Such data are poorly captured by conventional publications and are difficult for researchers to synthesize manually. Enabling CassavaLLM to integrate them would extend the model from literature-based assistance to a more comprehensive and quantitatively grounded view of cassava biology.

Longer term, we envisage the CassavaLLM model as a component of a connected, cross-crop knowledge ecosystem. As specialized models for other crops are developed, cross-species reasoning may become feasible, allowing researchers to transfer hypotheses and candidate genes across species and to use AI-assisted approaches more effectively in molecular breeding and crop improvement. Realizing this goal will require sustained community curation, transparent benchmarking and integration with experimental validation, so that domain-specific LLMs augment rather than replace mechanistic research.

## 5. Conclusions

In this study, we present CassavaLLM 1.0, the first LLM dedicated to cassava biology research and genomic breeding. Continued pre-training and supervised fine-tuning on a curated corpus of cassava publications achieved an 82% win rate over the base model, with supervised fine-tuning as the principal source of gain. Our evaluation shows that domain adaptation and retrieval augmentation are complementary: fine-tuning equips the model with the language and reasoning of cassava science, whereas retrieval supplies precise long-tail gene and omics facts that cannot be reliably memorized. The resulting CassavaLLM 1.0 outperformed state-of-the-art general-purpose LLMs, notably in knowledge-retrieval stability and gene-detail comprehension. Freely available without login, it offers an open-access tool to accelerate cassava functional-genomics research. Future work will integrate a structuredcassava knowledge graph and emerging data types such as single-cell and spatial transcriptomics, extending CassavaLLM toward a connected, cross-crop knowledge ecosystem for molecular breeding and crop improvement.

### CRediT authorship contribution statement

**Weixiao Zhang**: Writing – original draft, Investigation, Data curation. **Xiangming Shang**: Writing – original draft, Investigation. **Chaochao Li**: Methodology, Investigation. **Xiangnian Su**: Investigation. **Zeyuan Liu**: Investigation. **Meng Li**: Investigation. **Yibo Bai**: Investigation. **Jie Zhang**: Investigation. **Linnan Wu:** Investigation. **Qingqing Fu:** Investigation. **Yongfeng Zhou, Jianqiu Ye, and Wei Hu**: Conceptualization and Supervision, writing – review & editing and funding acquisition.

## Acknowledgments

This work was supported by the Project of National Key Laboratory of Tropical Crop Breeding (No.NKLTCB-RC202501; No.NKLTCBCXTD40). The Cassava Germplasm Resources Collection and Conservation Position of the National Special Tropical Crop Industry Technology System (CARS-11-HNYJQ), the Key Laboratory of Cassava Germplasm Resources Protection and Utilization, Ministry of Agriculture and Rural Affairs, and the National Tropical Plant Germplasm Repository—Cassava Germplasm Resources Sub-repository of the National Science and Technology Resource Sharing Service Platform of the Ministry of Science and Technology and the Ministry of Finance (NTPGRC2025-002). The National Natural Science Foundation of China (32502062).

---

**Fig.S1.**
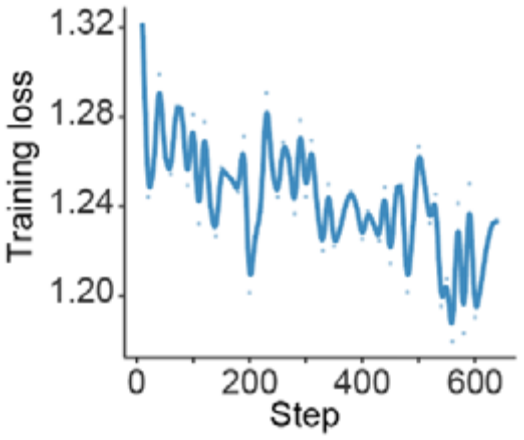
CPT training loss curve.

**Fig.S2.**
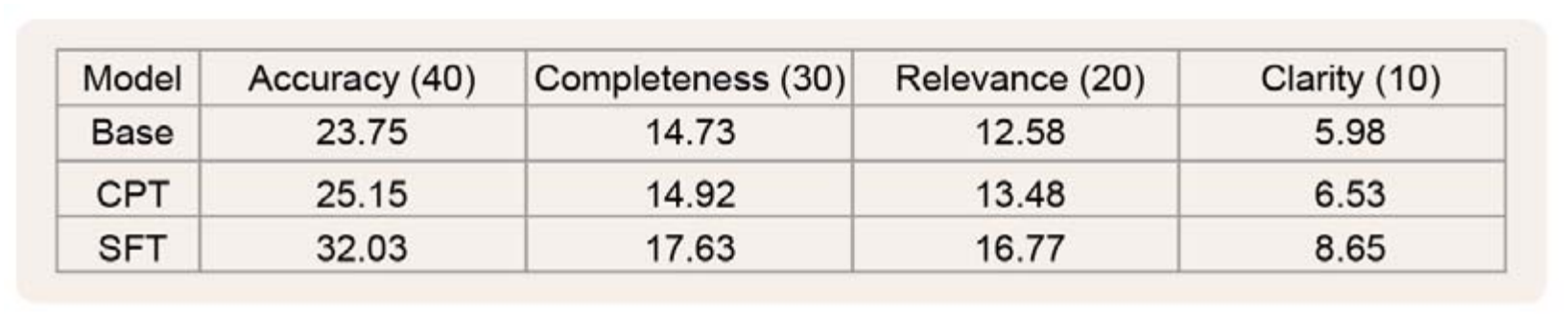
Human evaluation scores for the base, CPT and SFT models across four criteria: accuracy (40 points), completeness (30 points), relevance (20 points) and clarity (10 points).

**Fig.S3.**
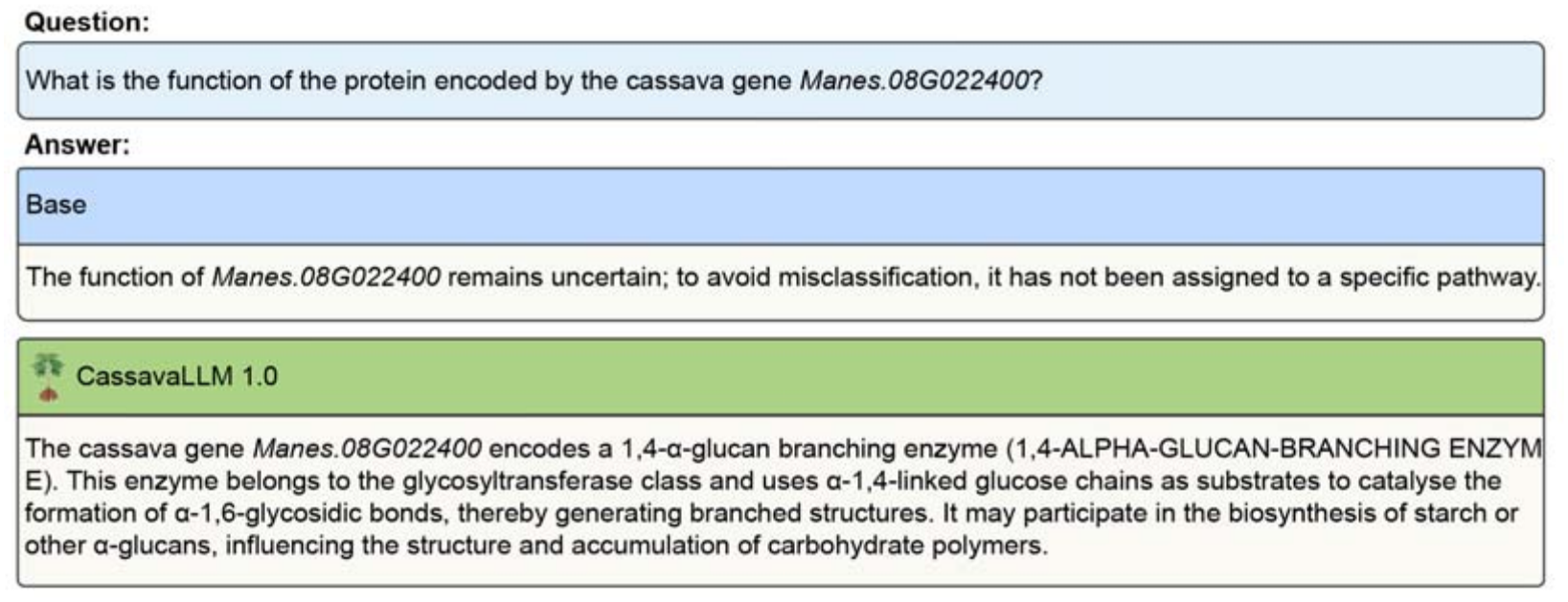
Comparison of cassava knowledge queries between CassavaLLM 1.0 and base model.

**Fig.S4.**
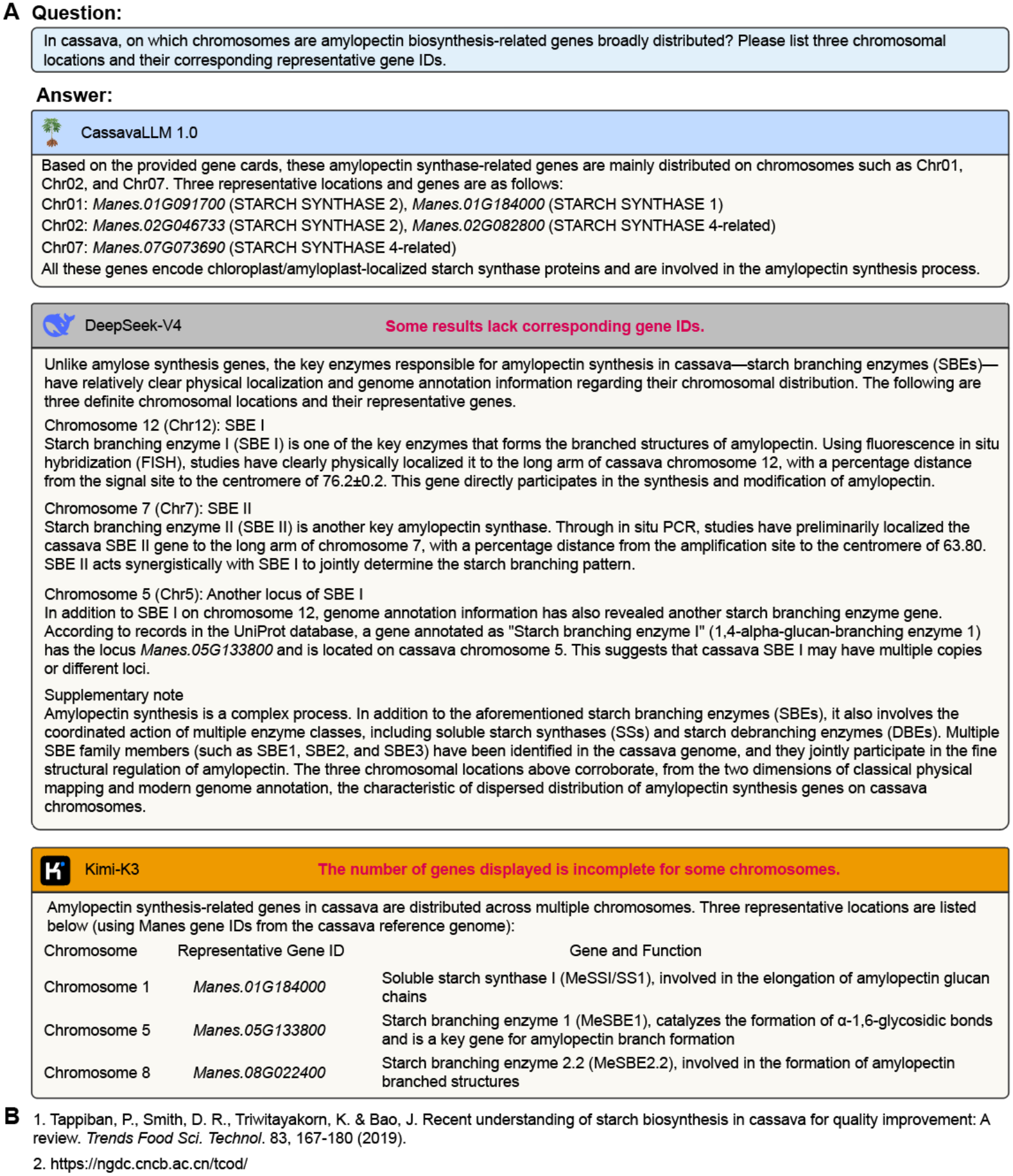
CassavaLLM 1.0 outperforms general-purpose LLMs in literature-grounded cassava gene knowledge A, Models were tasked with answering the query: “In cassava, on which chromosomes are amylopectin biosynthesis-related genes broadly distributed? Please list three chromosomal locations and their corresponding representative gene IDs.” Tested models included the CassavaLLM 1.0, DeepSeek and Kimi-K3; errors are highlighted in red. **B,** References identified from literature searches supporting the models’ response

## References

[1] S. Prochnik, P.R. Marri, B. Desany, P.D. Rabinowicz, C. Kodira, M. Mohiuddin, F. Rodriguez, C. Fauquet, J. Tohme, T. Harkins, D.S. Rokhsar, S. Rounsley, The cassava genome: current progress, future directions, Trop. Plant Biol. 5 (2012) 88–94. 10.1007/s12042-011-9088-z.

[2] K. Li, W. Zhu, K. Zeng, Z. Zhang, J. Ye, W. Ou, S. Rehman, B. Heuer, S. Chen, Proteome characterization of cassava (manihot esculenta crantz) somatic embryos, plantlets and tuberous roots, Proteome Sci. 8 (2010) 10. 10.1186/1477-5956-8-10.

[3] M.A. El-Sharkawy, Cassava biology and physiology., Plant Mol. Biol. 56 (2004) 481-501. 10.1007/s11103-005-2270-7.

[4] J. Majumdar, S. Naraseeyappa, S. Ankalaki, Analysis of agriculture data using data mining techniques: application of big data, J. Big Data 4 (2017) 20. 10.1186/s40537-017-0077-4.

[5] H. Naveed, A.U. Khan, S. Qiu, M. Saqib, S. Anwar, M. Usman, N. Akhtar, N. Barnes, A. Mian, A comprehensive overview of large language models, ACM Trans. Intell. Syst. Technol. 16 (2025) 1–72. 10.1145/3744746.

[6] F. Yang, H. Kong, J. Ying, Z. Chen, T. Luo, W. Jiang, Z. Yuan, Z. Wang, Z. Ma, S. Wang, W. Ma, X. Wang, X. Li, Z. Hu, X. Ma, M. Liu, X. Wang, F. Chen, N. Dong, SeedLLM·rice: a large language model integrated with rice biological knowledge graph, Mol. Plant. 18 (2025) 1118–1129. 10.1016/j.molp.2025.05.013.

[7] R. Zhang, Y. Wang, W. Yang, J. Wen, W. Liu, S. Zhi, G. Li, N. Chai, J. Huang, Y. Xie, X. Xie, L. Chen, M. Gu, Y.G. Liu, Q. Zhu, PlantGPT: an arabidopsis-based intelligent agent that answers questions about plant functional genomics (adv. Sci. 30/2025), Adv. Sci. 12 (2025) 71157. 10.1002/advs.71157.

[8] H.Y.I. Lam, X.E. Ong, M. Mutwil, Large language models in plant biology, Trends Plant Sci. 29 (2024) 1145–1155. 10.1016/j.tplants.2024.04.013.

[9] R. Sapkota, R. Qureshi, S.Z. Hassan, J. Shutske, M. Shoman, M. Sajjad, F.A. Dharejo, A. Paudel, J. Li, Z. Meng, F. Sadak, M.U. Hadi, M. Karkee, Multi-modal LLMs in agriculture: a comprehensive review, Unknown Journal (2024). 10.36227/techrxiv.172651082.24507804/v1.

[10] J. Gao, W. Liao, D. Nuyttens, P. Lootens, W. Xue, E. Alexandersson, J. Pieters, Cross-domain transfer learning for weed segmentation and mapping in precision farming using ground and UAV images, Expert Syst. Appl. 246 (2024) 122980. 10.1016/j.eswa.2023.122980.

[11] M. Saini, M. Kankanhalli, R. Jain, A flexible surveillance system architecture, 2009 Sixth IEEE International Conference On Advanced Video and Signal Based Surveillance (2009) 571–576. 10.1109/avss.2009.50.

[12] J. Li, Y. Jia, F. Li, X. Su, J. Luo, Y. Dong, C. Sun, Q. Cui, L. Wang, A. Li, Y. Shang, S. Huang, Y. Zhu, Y. Jia, An AI-powered knowledge hub for potato functional genomics., Plant Commun. 7 (2026) 101730. 10.1016/j.xplc.2026.101730.

[13] Q. Team, Qwen3.8-max: a new bar for coding and cowork. https://huggingface.co/Qwen/Qwen3.8-27B, 2026.

[14] C.X.X.Z. Bin Wang, MinerU: an open-source solution for precise document content extraction (2024).

[15] S. Chen, Ultrafast one-pass FASTQ data preprocessing, quality control, and deduplication using fastp., Imeta 2 (2023) e107. 10.1002/imt2.107.

[16] J.V. Bredeson, J.B. Lyons, S.E. Prochnik, G.A. Wu, C.M. Ha, E. Edsinger-Gonzales, J. Grimwood, J. Schmutz, I.Y. Rabbi, C. Egesi, P. Nauluvula, V. Lebot, J. Ndunguru, G. Mkamilo, R.S. Bart, T.L. Setter, R.M. Gleadow, P. Kulakow, M.E. Ferguson, S. Rounsley, D.S. Rokhsar, Sequencing wild and cultivated cassava and related species reveals extensive interspecific hybridization and genetic diversity, Nat. Biotechnol. 34 (2016) 562–570. 10.1038/nbt.3535.

[17] D. Kim, B. Langmead, S.L. Salzberg, HISAT: a fast spliced aligner with low memory requirements, Nat. Methods 12 (2015) 357–360. 10.1038/nmeth.3317.

[18] M. Pertea, D. Kim, G.M. Pertea, J.T. Leek, S.L. Salzberg, Transcript-level expression analysis of RNA-seq experiments with HISAT, StringTie and ballgown, Nat. Protoc. 11 (2016) 1650–1667. 10.1038/nprot.2016.095.

[19] W. Dai, X. Feng, L. Zhao, G. Bai, Z. Lin, W. Hu, X. Chen, Y. Chen, M. Luo, W. Wang, F. Chen, CassavaDB: an integrated multi-omics resource for functional genomics and molecular breeding of cassava., Innovation-Amsterdam 7 (2026) 101092. 10.1016/j.xinn.2025.101092.

[20] S. Pan, L. Luo, Y. Wang, C. Chen, J. Wang, X. Wu, Unifying large language models and knowledge graphs: a roadmap, IEEE Trans. Knowl. Data Eng. 36 (2024) 3580–3599. 10.1109/tkde.2024.3352100.

[21] G. Penedo, H. Kydlícek, L. Allal, A. Lozhkov, M. Mitchell, C. Raffel, L.V. Werra, T. Wolf, The FineWeb datasets: decanting the web for the finest text data at scale, Advances in Neural Information Processing Systems 37 (2024) 30811–30849. 10.52202/079017-0970.

[22] M.D. Andersen, P.K. Busk, I. Svendsen, B.L. Møller, Cytochromes p-450 from cassava (manihot esculenta crantz) catalyzing the first steps in the biosynthesis of the cyanogenic glucosides linamarin and lotaustralin. Cloning, functional expression in pichia pastoris, and substrate specificity of the isolated recombinant enzymes., J. Biol. Chem. 275 (2000) 1966–1975. 10.1074/jbc.275.3.1966.

[23] Q.E.A. van Oirschot, G.M. O’Brien, D. Dufour, M.A. El-Sharkawy, E. Mesa, The effect of pre-harvest pruning of cassava upon root deterioration and quality characteristics, J. Sci. Food. Agric. 80 (2000) 1866–1873. 10.1002/1097-0010(200010)80:133.0.co;2-h.

